# Patient-specific antimicrobial tolerance and resistome diversity in pediatric dental biofilms

**DOI:** 10.64898/2026.11.30.770414

**Authors:** Luana Mendonca Dias, Kelvin E Gonzalez, Aekta Patel, Shannon M. Wallet, Lisa K. McLellan, Robert C. Shields

## Abstract

Dental caries develops within complex supragingival plaque biofilms. Children are routinely assigned a clinical caries-risk category to guide preventive care, but whether that category reflects how their plaque communities respond to antimicrobial challenge remains unknown. Supragingival plaque samples from 28 systemically healthy pediatric donors were used to establish *ex vivo* biofilms and challenged with serial dilutions (2–1024 µg/mL) of sodium fluoride (NaF), chlorhexidine (CHX), tetracycline, vancomycin, and erythromycin. Biofilm inhibitory concentrations (BIC) and cell viability (CFU/mL) were evaluated. Community composition was profiled by full-length 16S rRNA long-read sequencing, while 12 antimicrobial resistance genes (ARGs) were quantified by absolute qPCR. Responses of biofilms to these agents exhibited pronounced patient-to-patient heterogeneity uncoupled from clinical caries-risk status or age. CHX exhibited the highest antibiofilm potency (11/28 biofilms inhibited at 2–4 µg/mL), whereas NaF (24/28) and erythromycin (18/28) frequently failed to achieve 50% biomass reduction. Biomass clearing correlated with bactericidal killing for CHX, vancomycin, and tetracycline but not for NaF, where biomass loss occurred without a corresponding loss of viability. Overall microbiome composition showed marked overlap between both high caries and low caries risk cohorts, despite enrichment of *Streptococcus mutans* and five other taxa in high-risk patients. The pediatric resistome was characterized by high carriage of *tetM, ermB*, and *qacJ*, but individual antibiotic-resistant gene presence did not predict functional biofilm tolerance. These findings demonstrate that conventional caries-risk classification does not reflect biofilm recalcitrance or genetic resistance profiles, underscoring the need for individualized, microbiome-informed strategies in pediatric dental care.

**IMPORTANCE:** Dental plaque is a polymicrobial community that can tolerate antimicrobial exposure and serve as a reservoir of antimicrobial resistance genes (ARGs). However, it is unclear whether children classified as high caries risk harbor biofilms that are more tolerant of antimicrobials, or that carry more ARGs, than those of children classified as low risk. Here, we show that pediatric plaque biofilms exhibit substantial patient-to-patient variation in antimicrobial susceptibility, microbiome composition, and presence of ARGs. We also demonstrated that the abundance of individual resistance genes did not consistently predict antimicrobial tolerance of the overall biofilms. Significantly, these findings demonstrate that clinically similar patients can harbor plaque communities with very different antimicrobial responses and resistance profiles. Understanding this individual variation may help guide future approaches that incorporate biofilm susceptibility and microbial characteristics into more personalized strategies for controlling dental plaque.

## INTRODUCTION

Dental caries is one of the most prevalent chronic diseases in children worldwide, developing when the plaque microbial community favor acid-producing and acid-tolerant bacteria (1, 2). Plaque biofilms comprise diverse bacterial communities, including abundant commensal streptococci (ie *Streptococcus oralis* and *Streptococcus sanguinis*), alongside species commonly associated with caries conditions (ie *Streptococcus mutans* and Veillonella sp) (3) (4). Clinically, pediatric dental caries risk is categorized by evaluating several factors, including previous and active caries experience, diet, oral hygiene, fluoride exposure, and other biological and behavioral indicators, to estimate future caries risk and guide preventative care (5, 6). Preventative care strategies target biofilm cariogenicity through professional dental cleanings, fluoride-based therapies and, when indicated, adjunctive antimicrobial agents (7). Although clinical risk assessment reliably predicts caries progression and guides treatment intensity (8), whether a patient’s risk category correlates with differences in the antimicrobial tolerance of their plaque biofilm is unknown.

Antimicrobial susceptibility has traditionally been evaluated using planktonic cultures and minimum inhibitory concentration (MIC) measurements, often focusing on individual microbial species (9). However, these approaches do not capture the behavior of microorganisms organized within complex, multispecies biofilms (10). Biofilm extracellular matrix architecture, metabolic heterogeneity, spatial organization, and interspecies interactions can collectively protect microbial communities from antimicrobial exposure, resulting in levels of phenotypic tolerance that cannot be predicted from planktonic MICs alone(11, 12). This distinction is important in dental plaque, where diverse microbial communities coexist within a highly structured biofilm that is repeatedly exposed to changes in the local microenvironment and antimicrobial exposures (11, 13). Despite this, the antimicrobial tolerance of patient-derived pediatric plaque biofilms is poorly characterized, and whether the tolerance of these microbial communities differ across clinically assessed caries-risk groups has not yet been established.

Beyond phenotypic tolerance, dental plaque serves as a major reservoir of antimicrobial resistance genes (ARGs) that may contribute to the persistence and dissemination of antimicrobial resistance within the oral microbiome (14). Within dense biofilm communities, the close spatial proximity of bacterial cells and the presence of mobile genetic elements (MGE) may provide opportunities for horizontal gene transfer (15). While oral biofilm models demonstrate ARG transfer via conjugation and transformation (16), the frequency and relative contribution of these mechanisms are insufficiently explored. Key oral resistance determinants include genes encoding ribosomal-protection proteins that confer tetracycline resistance (e.g. *tetM*), 23S rRNA methylases mediating macrolide resistance (e.g. *ermB*), and *qac* determinants that reduce susceptibility to cationic antiseptics (14, 17). The abundance and distribution of these resistance determinants vary considerably across individuals, with distinct resistome profiles within otherwise clinically similar populations (18). However, whether specific ARGs correlate with designated caries risk or whether the oral resistome is predominantly shaped by individualized factors independent of clinical risk classification is unknown.

Here, we combined clinical caries-risk classification with *ex vivo* culture assays and resistance gene profiling directly in patient-derived pediatric supragingival plaque biofilms. We determined biofilm inhibitory concentrations (BICs) across a panel of antibiotics, chlorhexidine (CHX), and sodium fluoride (NaF), alongside the quantification of corresponding resistance determinants. We demonstrate that antimicrobial tolerance and resistome load cannot be predicted by baseline clinical caries-risk grouping or age. Instead, pediatric plaque biofilms exhibit substantial inter-individual heterogeneity, displaying distinct phenotypic tolerance profiles and variable ARG abundance uncoupled from clinical status. These findings reveal a pronounced disconnect between conventional clinical risk stratification and the functional antimicrobial phenotypes of oral biofilms, underscoring the need for more personalized, microbiome-informed approaches to pediatric oral healthcare.

## Materials and Methods

### Supragingival sample collection

Children aged from 4 years and 2 months to 12 years and 6 months were recruited at Clinic/Institution. Participants were stratified into three developmental stages: early (<6 years), middle (>6 to 9 years), and late (>9 years). The study protocol was approved by the University of Florida Institutional Review Board (#202202824) and written informed consent was obtained from parents/guardians prior to enrollment. To acquire the samples, all participants were instructed to refrain from performing oral hygiene procedures for at least 8 h prior to dental plaque collection, which was conducted between 8:00 a.m. and 11:00 a.m. Supragingival plaque was collected from tooth surfaces free of carious lesions (ICDAS = 0). Each plaque sample consisted of material obtained from at least two dental sites using sterile periodontal curettes. Samples were not collected from exposed root surfaces, and any samples contaminated with blood were discarded. Plaque samples acquired were transferred into sterile microcentrifuge tubes containing 250 μL of 10 mM sodium phosphate buffer (NaH₂PO₄; pH 7.0) and immediately transported on ice and stored at -80°C.

### Biofilm inhibitory concentration (BIC) determinations

(sBHI;Each patient sample was processed individually throughout, so that one biofilm series was established per patient (n = 28). For this, individual plaque samples were thawed on ice, homogenized, and a 50 µL aliquot of each was inoculated into supplemented Brain Heart Infusion broth BHI supplemented with 0.0001% w/v mucin, 0.0005% w/v hemin, and 0.00005% w/v vitamin K) and incubated for 16 h at 37°C in 5% CO₂. After 16 h, cultures were diluted 1:20 in fresh sBHI to standardize the inoculum to approximately 10^7^ CFU/mL (OD₆₀₀ ≈ 0.6). Prior to biofilm inoculation, 96-well flat-bottom microtiter plates were coated with human saliva (IRB #201600877) for 2 h to allow the pellicle formation (19, 20). Two-fold serial dilutions of erythromycin, tetracycline, sodium fluoride (NaF), chlorhexidine (CHX), and vancomycin were prepared in sBHI across a concentration gradient ranging from 2 to 1024 µg/mL in 96-well flat-bottom microtiter plates (21). Untreated cultures (CT) and vehicle controls (VC) containing 0.1% DMSO were included for each patient sample. Plates were incubated statically for 24 h at 37 °C in 5% CO₂ to facilitate biofilm formation. Biofilm biomass was quantified using the crystal violet (CV) assay as described previously (22, 23). The biofilm inhibitory concentration (BIC) was defined, for each patient-derived biofilm, as the lowest concentration that reduced biofilm biomass by 50% relative to that patient’s untreated control. To assess viable bacterial cells, biofilms treated at baseline, BIC, and 2x BIC were quantified by serial dilution (PBS; 10⁻¹–10⁻⁴) and plated in duplicate on 5% blood agar. Plates were incubated at 37 °C in 5% CO₂ for 24 h and surviving populations were enumerated as CFU/mL (19).

### Oxford Nanopore full-length 16S rRNA sequencing and taxonomic profiling

Total genomic DNA was extracted separately from each patient’s supragingival plaque sample using the MasterPure™ Gram Positive DNA Purification Kit (Biosearch Technologies, USA) with enzymatic lysis modifications described previously (24). Full-length bacterial 16S rRNA genes were amplified from each sample individually and prepared as separately barcoded libraries for long-read sequencing using Oxford Nanopore Technologies (ONT) V14 library preparation chemistry. Libraries were sequenced using R10.4.1 flow cells (25). Raw sequencing data were basecalled using Dorado with the super-accuracy model (SUP v4.3). Basecalled reads were quality filtered and taxonomically classified using Emu v3.5.1 against the rrnDB v5.6 and NCBI Targeted Loci databases to generate genus- and species-level abundance profiles for all 28 samples (26).

### Quantitative PCR (qPCR) of antimicrobial resistance genes

Synthetic plasmid standards containing target amplicon sequences separated by ∼15-bp spacers in a pMB1-derived backbone were synthesized by Integrated DNA Technologies (IDT) (Table S1). Purified plasmid DNA (QIAprep Spin Miniprep Kit, Qiagen) was quantified to calculate molecular weight and copy number, followed by serial dilution to generate standard curves for absolute quantification of each target. qPCR was performed on a Bio-Rad CFX96 Real-Time PCR System in 10 µL reactions containing 1X iTaq Universal SYBR Green master mix, 300 nM forward and reverse primer, 10 ng template DNA (1 µL) from an individual patient sample, and nuclease free water, run in technical triplicate with no template controls. Broad-range primers were designed against aligned consensus sequences of target species to encompass genetic variants. The ARG panel targeted *qacJ*, *qacB*, *qacEΔ1*, *ermB*, *ermF*, *tetM*, *tetW*, *tetO*, *vanA*, *vanB*, *mef(E)*, and *eriCF1*. In addition, the markers int/xis, associated with the integrase and excisionase of Tn916-family integrative and conjugative elements, and rep, associated with the qacJ-carrying integrative and mobilizable element described in oral streptococci, were quantified using the same qPCR approach. Primer sequences and expected amplicon sizes for all targets are provided in Table S2. Amplification specificity was confirmed by melt-curve analysis, and ARG abundance is reported as absolute gene copies per reaction from a standardized 10 ng of template DNA per sample. The 16S rRNA gene was quantified in parallel as an index of total bacterial load.

### Statistical analysis

Statistical analyses were performed in R version 4.5.3. Antimicrobial responses were first summarized as normalized area under the curve (AUC) and compared by caries risk and developmental age using Wilcoxon rank-sum and Kruskal-Wallis tests, respectively (27–29). Microbial diversity was then assessed using the Shannon index, while differences in overall community composition were evaluated using Bray-Curtis dissimilarity, visualized by principal coordinates analysis (PCoA), and tested by PERMANOVA (30, 31). Differential abundance between groups was evaluated using ANCOM-BC2 (32), and associations between bacterial species were assessed using Spearman correlation. Data visualization was performed using packages including ggplot2 and ComplexHeatmap. Sequencing data, the complete list of R packages, and the R scripts used for data processing and statistical analyses are available through the GitHub [https://github.com/theshieldslab/oralmicrobiomeresistome] repository provided in the Supplementary Materials.

### Data availability

Sequencing reads have been deposited to the Sequence Read Archive under BioProject accession number PRJNA1566061.

## Results

### Response of pediatric plaque samples to antibiotic challenges is independent of clinical risk and age

To determine whether clinical caries-risk classification or developmental age predicts antimicrobial susceptibility, patient-derived supragingival plaque biofilms (n = 28) were challenged with two-fold serial dilutions of NaF, CHX, tetracycline, vancomycin, and erythromycin (2–1024 µg/mL). Hierarchical clustering based on patient-specific BIC_50_ revealed marked antimicrobial-specific efficacy and extensive patient-to-patient heterogeneity (Fig. 1). CHX exhibited the greatest overall antibiofilm activity, with 11 of 28 samples reaching ≥50% biomass reduction at 2–4 µg/mL and only one sample failing to reach this threshold (BIC_50_ >1024 µg/mL) (Fig. 1). Vancomycin also achieved ≥50% biomass inhibition in all patient-derived biofilms, although 21 of 28 samples required concentrations ≥64 µg/mL. In contrast, tetracycline showed an intermediate and heterogeneous response (BIC 32 to >1024 µg/mL), whereas erythromycin and NaF exhibited limited biomass inhibition, with 18 of 28 (64.3%) and 24 of 28 (85.7%) samples respectively failing to reach 50% biomass reduction within the tested concentration range (Fig. 1).

**FIG 1.**
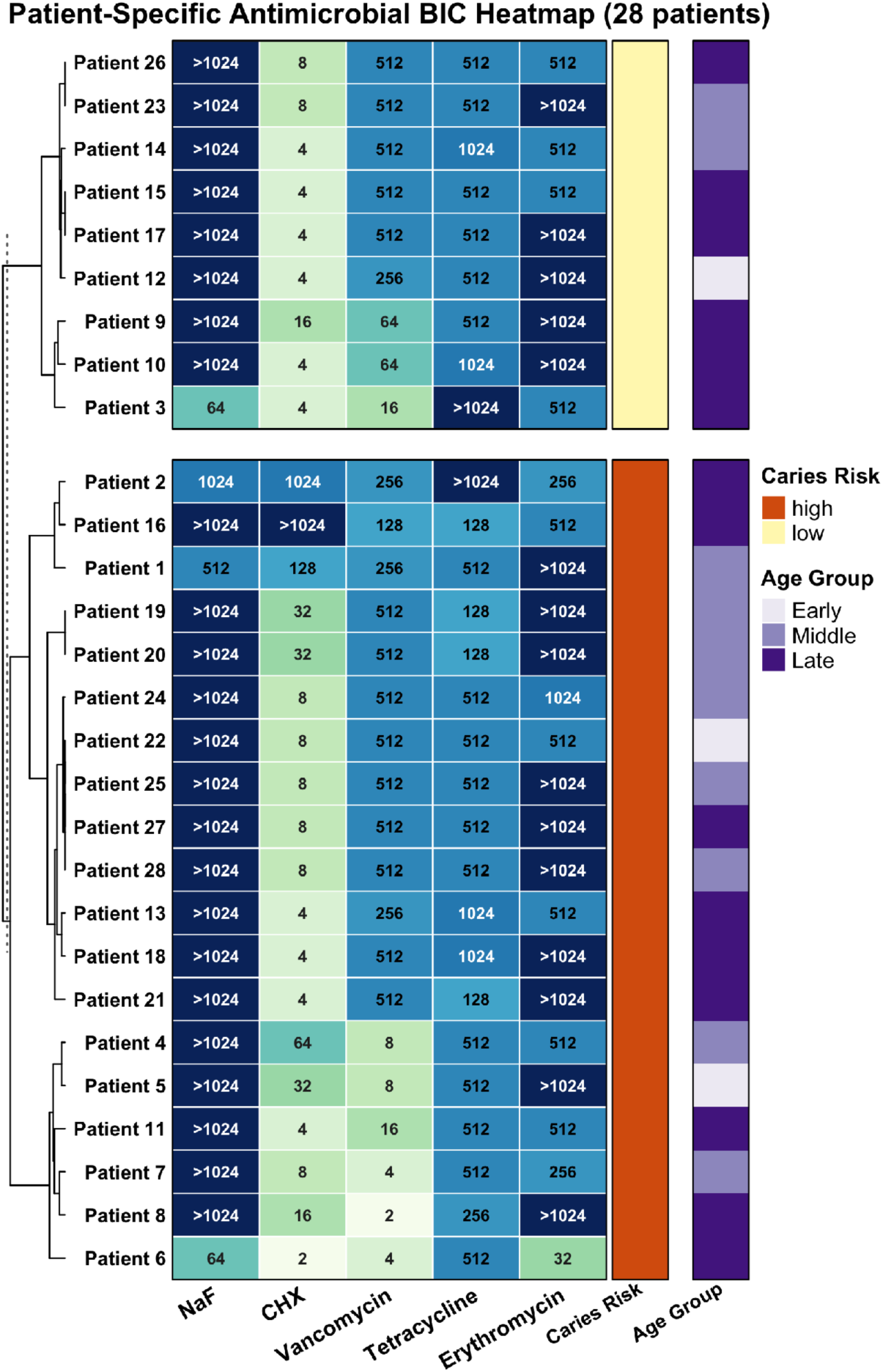
Inter-patient biofilm inhibitory concentration (BIC) susceptibility profiling. Heatmap depicting patient-specific biofilm inhibitory concentrations (BIC) for sodium fluoride (NaF), chlorhexidine (CHX), vancomycin, tetracycline, and erythromycin across 28 patient-derived pediatric plaque biofilms. Values of each cell indicate the antimicrobial concentration (µg/mL) required to reduce biofilm biomass by approximately 50%; values >1024 µg/mL indicate that this threshold was not reached within the tested concentration range. Patients were hierarchically clustered according to their antimicrobial susceptibility profiles. Annotation bar indicates clinical caries-risk classification (high or low) and developmental age group (early, middle, or late).

Normalized area under the curve (AUC) analysis confirmed that antimicrobial responses were decoupled from clinical risk stratification (Fig. 2A). Biofilms from high- and low-caries-risk children exhibited nearly identical AUC distributions for NaF (81.5% vs. 81.6%; Wilcoxon rank-sum test, p = 0.467), tetracycline (67.4% vs. 69.6%; p = 0.595) and vancomycin (62.1% vs. 60.2%; p = 0.845). Although CHX produced the lowest overall AUC values, reflecting robust biofilm inhibition, responses overlapped between high- and low-risk groups (48.0% vs. 54.8%). Similarly, erythromycin susceptibility varied widely within both groups (AUC range: 56.8–78.7% in high-risk; 55.1–76.0% in low-risk) without significant separation by clinical tier or developmental age (Fig. S1).

**FIG 2.**
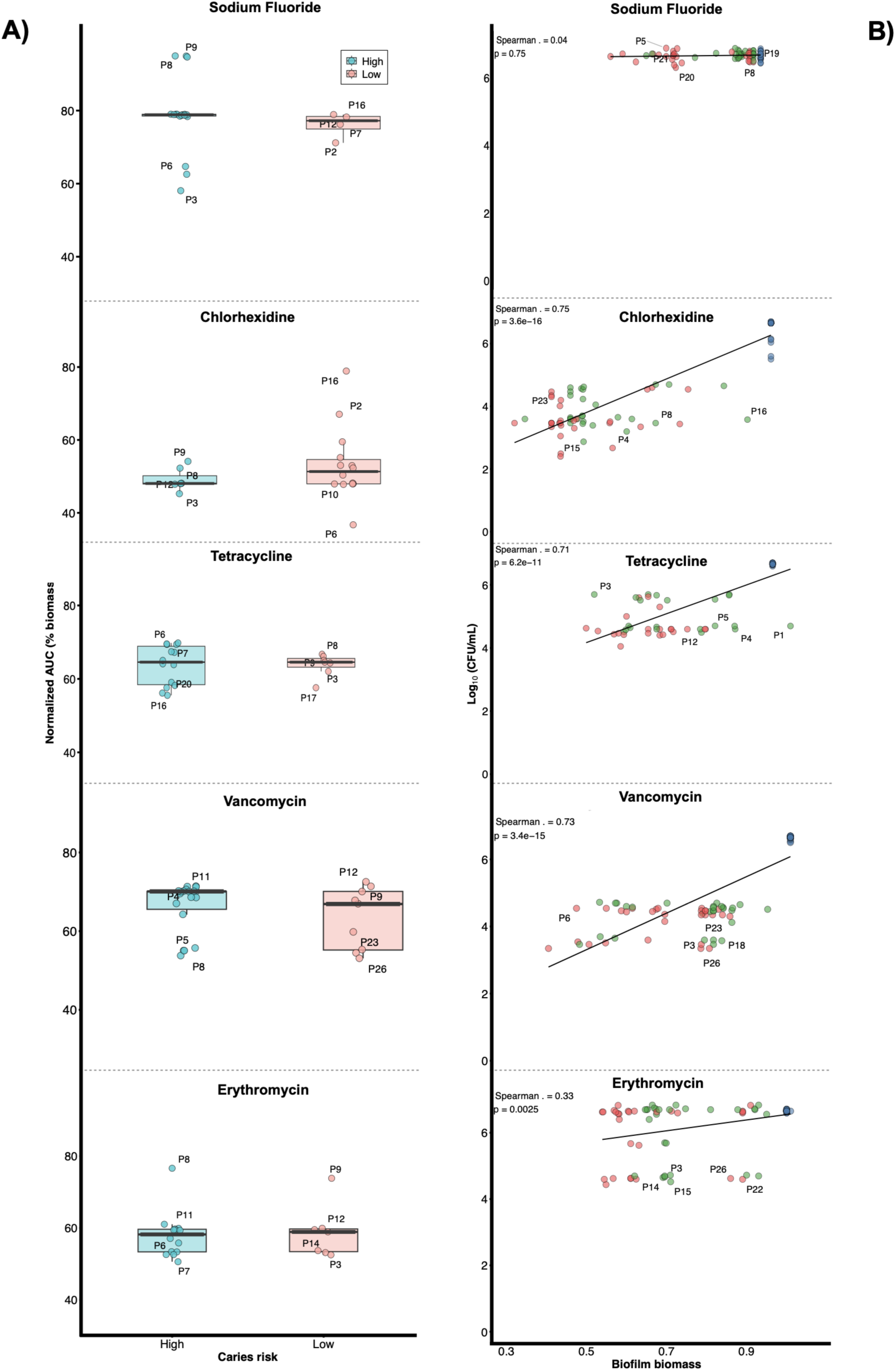
Antimicrobial susceptibility and biomass–viability relationships in patient-derived pediatric plaque biofilms. (A) Normalized area under the curve (AUC) of biofilm biomass responses to sodium fluoride (NaF), chlorhexidine (CHX), tetracycline, vancomycin, and erythromycin in high- and low-caries-risk patients. Boxplots show the distribution of normalized AUC values for each caries-risk group, with individual patient samples indicated by points. No significant differences in antimicrobial response were observed between high- and low-caries-risk groups (Wilcoxon rank-sum test, *P* > 0.05). (B) Relationship between biofilm biomass and viable bacterial counts (CFU/mL) following antimicrobial exposure. Spearman correlation analysis showed strong positive correlations for CHX (ρ = 0.747, *P* < 0.0001), vancomycin (ρ = 0.730, *P* < 0.0001), and tetracycline (ρ = 0.712, *P* < 0.0001), a weaker positive correlation for erythromycin (ρ = 0.326, *P* = 0.0025), and no significant correlation for NaF (ρ = 0.036, *P* = 0.748).

### Antibiofilm disruption uncouples from viable cell reduction in an agent-dependent manner

To establish whether reductions in biofilm biomass correspond to loss of bacterial viability, viable bacterial cells (CFU/mL) were quantified at baseline, BIC, and 2×BIC for each patient-derived biofilm (Fig. 2B). The extent of killing differed markedly among agents and did not always track the biomass reductions described above. Membrane- and cell-wall-targeting agents produced the most pronounced bactericidal effects. CHX reduced viable counts by a mean of 2.63 and 2.92 log_10_ CFU at BIC and 2×BIC, respectively, while vancomycin reduced viable counts by 2.34 and 2.49 log_10_ CFU/mL (*P* < 0.0001). Tetracycline exhibited bactericidal activity intermediate between these cell-wall- and membrane-active agents and erythromycin (1.58 and 2.02 log_10_ CFU reductions; *P*< 0.0001), whereas erythromycin produced more modest reductions that achieved significance only at 2×BIC (0.61 log_10_ at BIC, *P* = 0.050; 0.68 log₁₀ at 2×BIC, *P* = 0.0008). Conversely, NaF produced no significant reduction relative to untreated controls at either BIC (*P* = 0.066) or 2×BIC (*P* = 0.133).

Spearman rank correlation analysis showed that the relationship between biofilm biomass reduction and viable-cell reduction was agent-dependent (Fig. 2B). Significant positive correlations between biomass (CV) and viability (CFU/mL) reductions were observed for CHX (*ρ* = 0.747, *P* < 0.0001), vancomycin (ρ = 0.730, *P* < 0.0001), and tetracycline (*ρ* = 0.712, *P* < 0.0001). Erythromycin exhibited a weaker correlation (*ρ* = 0.326, *P* = 0.0025), while NaF showed no correlation (*ρ* = 0.036, *P* = 0.748). Thus, while biomass reduction was associated with decreased viability for CHX, vancomycin, and tetracycline, this relationship was weak for erythromycin and absent for NaF (Fig. 2B).

### Supragingival microbiome composition displays individualized diversity with enrichment of caries-associated taxa

Full-length 16S rRNA gene sequencing resolved genus- and species-level taxonomic compositions across all 28 patient samples. *Streptococcus* was the dominant genus overall (mean relative abundance of 26.93%), followed by *Selenomonas* (6.97%), *Neisseria* (5.30%), *Campylobacter* (4.97%), *Veillonella* (4.90%), *Aggregatibacter* (4.18%), *Cardiobacterium* (3.44%), *Fusobacterium* (2.79%), *Gemella* (2.62%), and *Actinomyces* (2.41%) (Fig. 3A). Genus-level alpha diversity varied widely among individuals (Shannon index range: 1.64-3.70) (Fig. 3B). Principal coordinates analysis (PCoA) of Bray–Curtis distances demonstrated that global community composition did not separate by caries-risk status (PERMANOVA: F = 0.589, R² = 0.022, p = 0.885) (Fig. 3C). Although high-caries-risk patients trended toward higher mean diversity than low-risk patients (mean: 2.81 vs. 2.52; median: 2.92 vs. 2.69), this difference was not statistically significant (Wilcoxon rank-sum test, W = 52, *P* = 0.1045).

**FIG 3.**
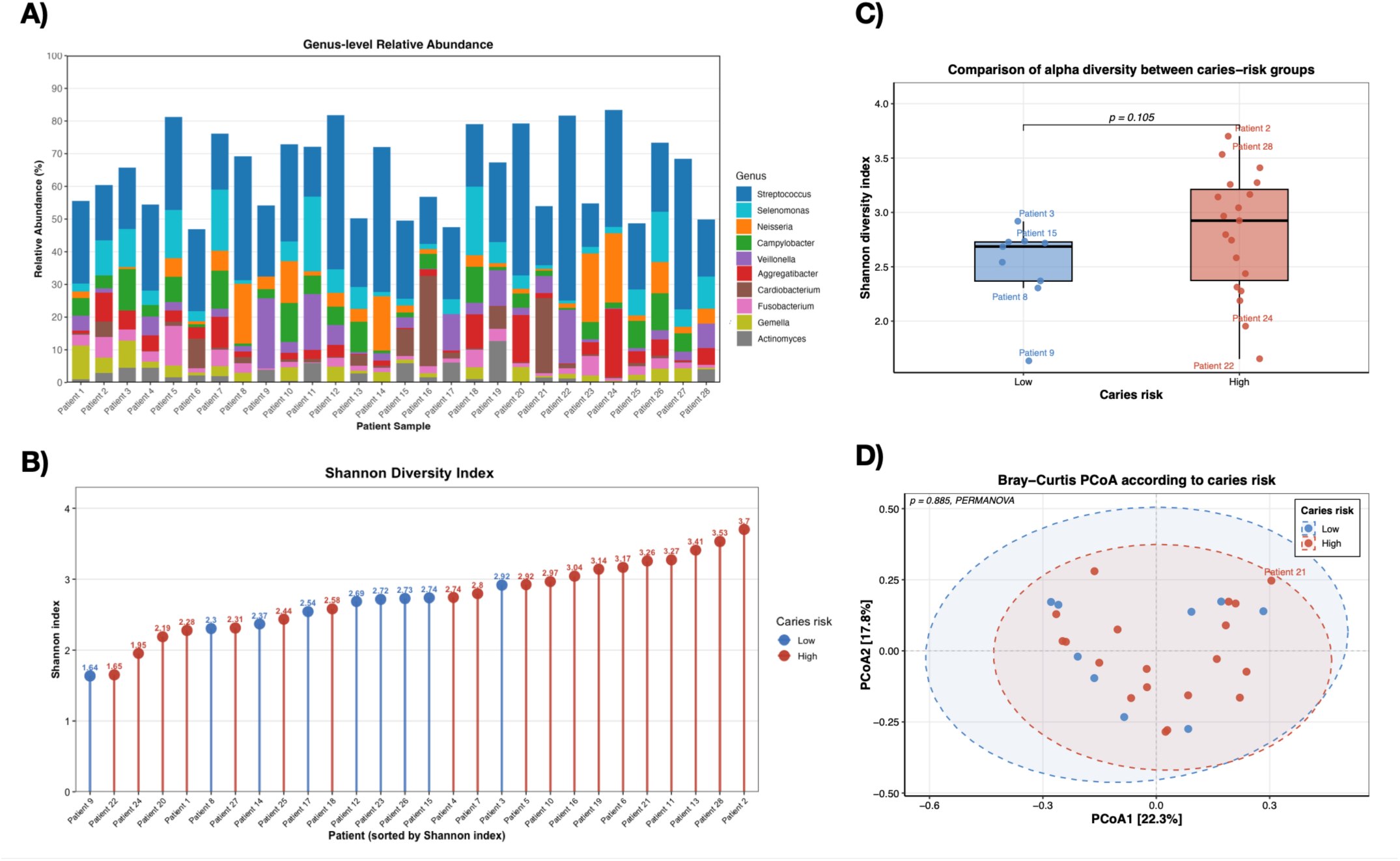
Supragingival microbiome structure and diversity across caries-risk profiles. (A) Genus-level relative abundance of supragingival plaque communities from pediatric patients, showing the predominant bacterial genera and inter-patient variation in community composition. (B) Shannon diversity index for individual patient samples. (C) Comparison of Shannon alpha diversity between low- and high-caries-risk groups, showing no significant difference (Wilcoxon rank-sum test, *P* = 0.105). (D) Principal coordinates analysis (PCoA) based on Bray–Curtis dissimilarity, showing substantial overlap between caries-risk groups and no significant difference in overall microbial community composition (PERMANOVA, *F* = 0.589, R² = 0.022, *P* = 0.885).

At the species level, *S. oralis* was the most abundant species reaching up to 36% relative abundance in select samples, alongside patient specific enrichments of *Streptococcus sanguinis*, *Veillonella parvula*, *Cardiobacterium valvarum*, *Neisseria subflava*, *Aggregatibacter aphrophilus*, and *Gemella morbillorum* (Fig. 4A). Despite overall community overlap, differential abundance testing (ANCOM-BC2) identified seven taxa significantly enriched in high-risk patients (Fig. 4B). *Streptococcus mutans* exhibited the strongest association (1.65% vs. 0.13%; p = 0.000247; log_2_FC = 3.69) with significant enrichment also detected for *Veillonella atypica* (*P* = 0.0277), *Campylobacter massiliensis* (*P* = 0.0350), *Brevibacillus brevis* (P = 0.0359), *Streptococcus* sp. FDAARGOS_192 (*P* = 0.0366), *Fusobacterium pseudoperiodonticum* (*P* = 0.0429), and *Leptotrichia wadei* (*P* = 0.0466). Species co-occurrence analysis revealed distinct ecological compositions across patients. Among the 15 most abundant species, high caries risk biofilms (n = 19) showed five positive correlations at |r| ≥ 0.50 and no negative correlations at that threshold (Fig. 5). The strongest association was observed between *Neisseria macacae* and *Aggregatibacter aphrophilus* (r = 0.965), followed by *Streptococcus sanguinis* and *N. macacae* (r = 0.838), *S. sanguinis* and *A. aphrophilus* (r = 0.777), *Streptococcus oralis* and *Aggregatibacter* sp. (r = 0.597), and *Cardiobacterium valvarum* and *Corynebacterium* sp. (r = 0.554). By comparison, low caries risk biofilms (n = 9) showed 24 positive and two negative correlations at the same threshold (data not shown), the strongest being *Abiotrophia defectiva* and *S. sanguinis* (r = 0.993), *N. macacae* and *S. sanguinis (r = 0.937)*, and *A. defectiva* and *N. macacae* (r = 0.933). Because the low caries risk group was half the size of the high caries risk group, correlation estimates in that group are less stable, and this apparent difference in network density should be interpreted with caution.

**FIG 4.**
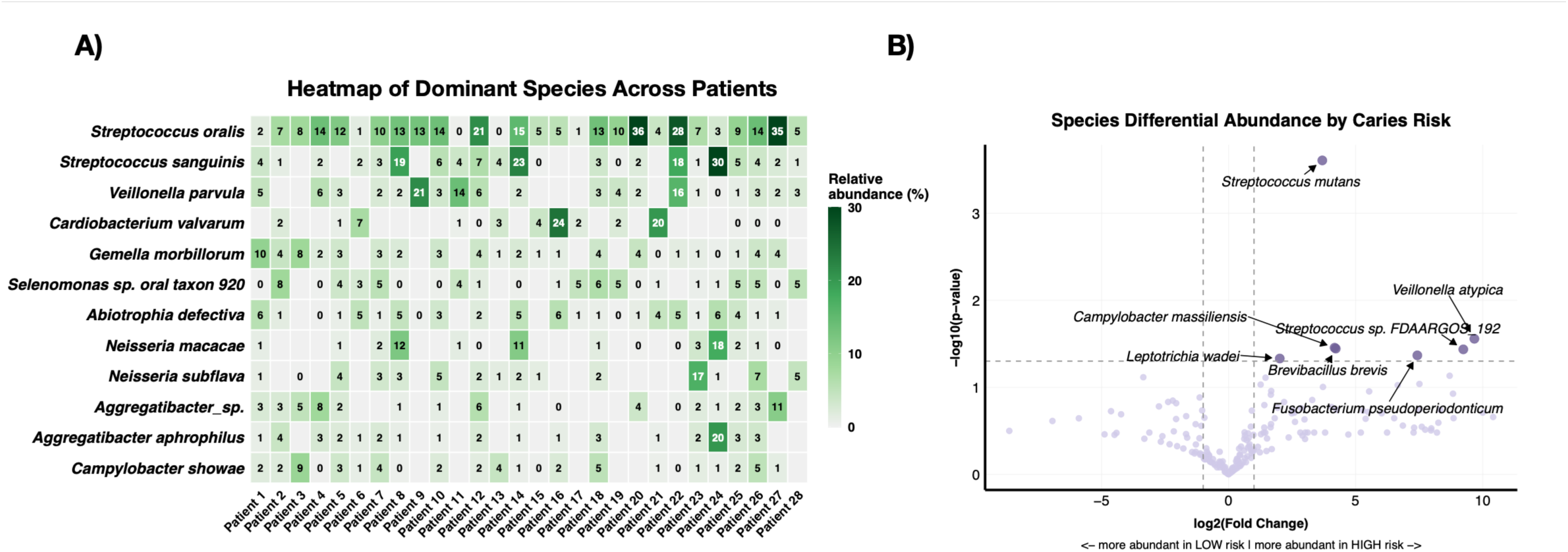
Species-level composition and differential abundance in pediatric supragingival plaque. (A) Heatmap showing the relative abundance of the dominant bacterial species across the 28 patient-derived supragingival plaque samples. Values indicate the relative abundance (%) of each species, illustrating substantial inter-patient variation in species composition. (B) Differential abundance analysis comparing bacterial species between high- and low-caries-risk patients. The volcano plot shows Log₂ fold change versus −log₁₀(*P* value), with positive log₂ fold-change values indicating greater abundance in high-caries-risk patients and negative values indicating greater abundance in low-caries-risk patients.

**FIG 5.**
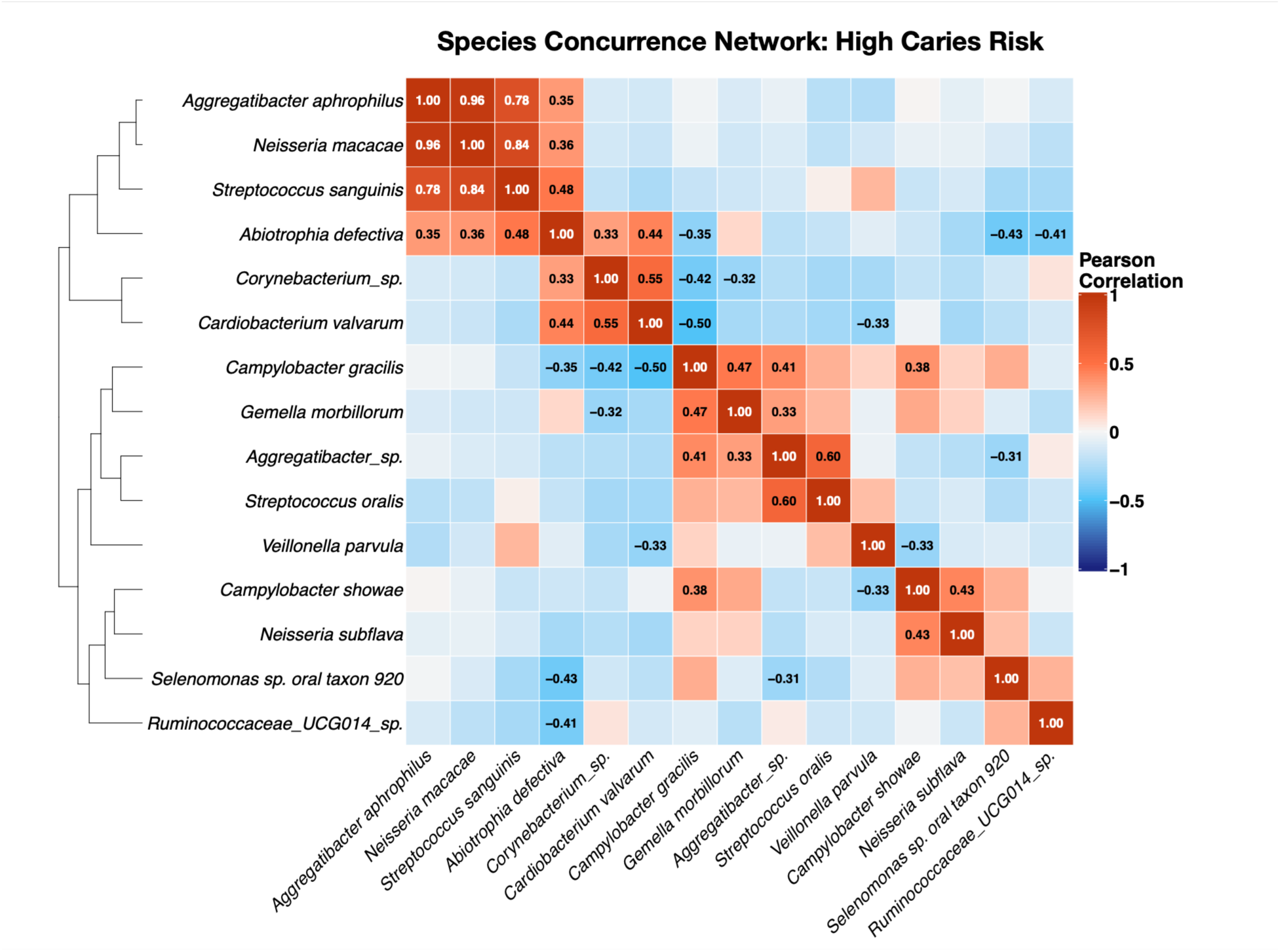
Species co-occurrence network in high-caries-risk patients. Pairwise Pearson correlations among the 15 most abundant bacterial species across high-caries-risk patients (n = 19). The color scale represents the direction and strength of the correlation, with positive and negative associations shown according to the scale; hierarchical clustering groups species with similar correlation patterns. Correlation values are displayed where |r| ≥ 0.30.

### The pediatric plaque resistome is characterized by high *tetM* and *ermB* carriage and limited phenotype–genotype concordance

Absolute quantification of 12 target resistance determinants revealed distinct resistome profiles across individual patients (Fig. 6). ARG abundance is expressed throughout as gene copies per reaction from a standardized 10 ng of template DNA. The ribosomal protection gene, tetM, was the most abundant determinant (median, 24,900; mean, 9.16 × 105 copies per reaction), followed by the macrolide methylase *ermB* (median, 8,945; mean, 2.94 × 10^5^) and the antiseptic efflux gene *qacJ* (median, 477; mean, 1.95 × 10^5)^ (Fig. 6). Intermediate copy numbers were observed for *vanA (median, 629; mean, 1.93 × 10*^4^), *qacB* (median, 377; mean, 4.60 × 10^3^), *qacEΔ1* (median, 69; mean, 4.23 × 10^3^), *tetW* (median, 276; mean, 1.20 × 10^3^), and *vanB* (median, 170; mean, 1.09 × 10^3^). The remaining genes were detected at comparatively lower levels, including *ermF* (median, 28; mean, 319), *tetO* (median, 28; mean, 117), *mef(E)* (median, 16; mean, 77), and *eriCF1* (median, 15; mean, 16). *vanA* was quantified in 27 of 28 samples; the remaining sample did not amplify.

**FIG 6.**
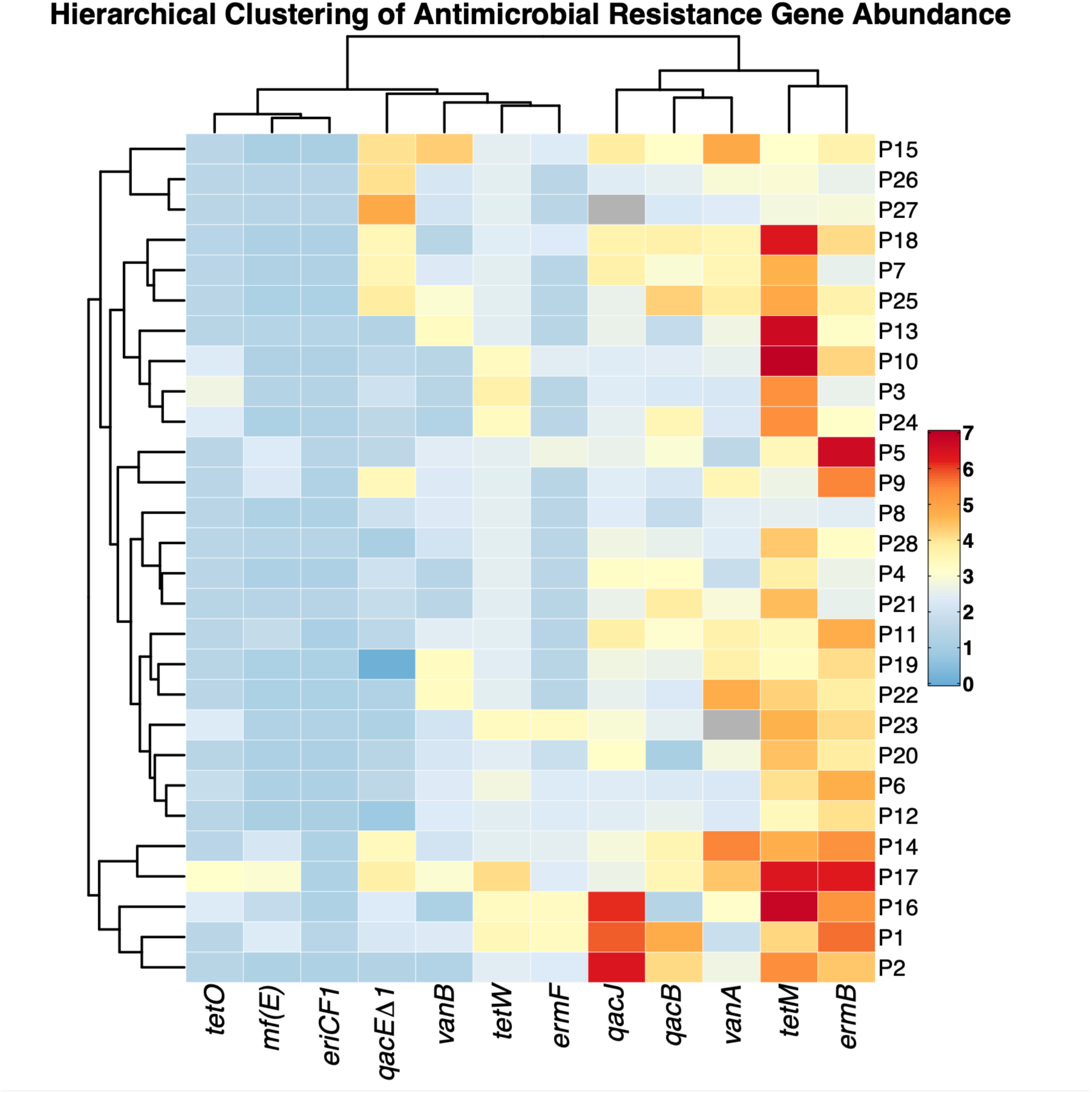
Patient-specific antimicrobial resistance gene abundance profiles. Heatmap showing ARG abundance (log_10_ gene copies per reaction, from 10 ng template DNA) across patient-derived supragingival plaque samples. Rows represent individual patients and columns represent resistance genes, with hierarchical clustering based on ARG abundance profiles.

Genotype-phenotype correlation analysis revealed gene-specific relationships between ARG abundance and the corresponding antimicrobial BIC (Fig. 7A). The strongest association was observed between *vanA* abundance and vancomycin BIC (Spearman ρ = 0.469, *P* = 0.0135), with higher *vanA* abundance associated with higher vancomycin BIC. Positive trends were also observed between *tetM* and tetracycline BIC (ρ = 0.374, *P* = 0.0502) and between *qacJ* and CHX BIC (ρ = 0.369, *P* = 0.0694). In contrast, *ermF* (ρ = 0.142, *P* = 0.4713), *ermB* (ρ = 0.124, *P* = 0.5299), *mef(E)* (ρ = 0.096, *P* = 0.6284), *vanB* (ρ = 0.074, *P* = 0.7074), *tetW* (ρ = 0.047, *P* = 0.8130), *tetO* (ρ = 0.025, *P* = 0.9004), *qacB* (ρ = −0.031, *P* = 0.8770), and *qacEΔ1* (ρ = −0.086, *P* = 0.6624) showed no associations with their corresponding antimicrobial BIC. *eriCF1* abundance was also not significantly associated with NaF BIC (ρ = −0.194, *P* = 0.3229). None of the associations remained statistically significant after correction for multiple comparisons (FDR-adjusted *P* ≥ 0.1488).

**FIG 7.**
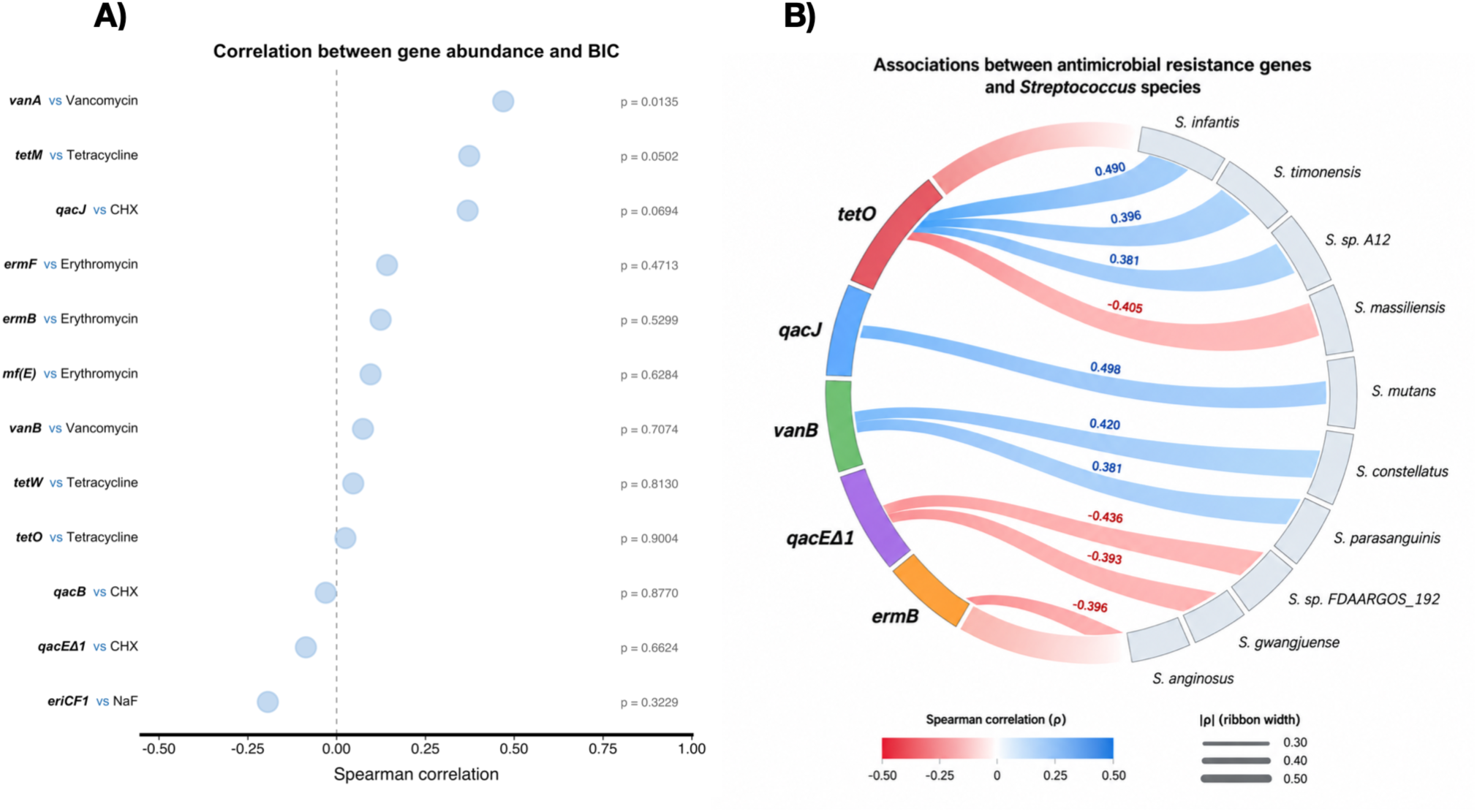
Associations between antimicrobial resistance genes, antimicrobial susceptibility, and *Streptococcus* species. (A) Spearman correlations between ARG abundance and BIC for the corresponding antimicrobial agents. (B) Associations between ARG abundance and *Streptococcus* species abundance. Ribbons represent Spearman correlations (ρ), with direction indicated by color and strength by ribbon width.

Finally, species-gene network analysis identified 10 significant associations between antimicrobial resistance genes and *Streptococcus* species (Fig. 7B). Plaque communities with a higher abundance of a given resistance gene also tended to contain a higher relative abundance of the correlated species. Positive correlations were observed for qacJ with *S. mutans* (ρ = 0.498), *tetO* with *S. infantis* (ρ = 0.490), *vanB* with *S. constellatus* (ρ = 0.420), *tetO* with *S. timonensis* (ρ = 0.396), *vanB* with *S. parasanguinis* (ρ = 0.381), and *tetO* with S. sp. A12 (ρ = 0.381). Negative correlations were detected between *qacE*Δ1 and S. sp. FDAARGOS_192 (ρ = −0.436), *tetO* and *S. massiliensis* (ρ = −0.405), *ermB* and *S. anginosus* (ρ = −0.396), and *qacE*Δ1 and *S. gwangjuense* (ρ = −0.393). Overall, these results indicate that only a small number of specific gene–species associations were identified.

## Discussion

In this study, patient-derived pediatric plaque biofilms showed substantial inter-patient variation in antimicrobial susceptibility and microbial composition. Although the overall microbial communities showed overlap between caries-risk groups, specific bacterial species, including *S. mutans*, *V. atypica*, *C. massiliensis*, *Streptococcus* sp. FDAARGOS_192, *F. pseudoperiodonticum*, and *L. wadei*, were enriched in high-risk patients. The plaque resistome also varied between patients, with differences in the abundance of key resistance determinants. Notably, this resistance gene burden was largely uncoupled from phenotype: the most abundant determinants did not predict which biofilms resisted antimicrobial challenge. Together, these findings highlight the heterogeneity of pediatric plaque biofilms and the value of connecting antimicrobial susceptibility, microbiome, and resistome analyses to better characterize patient-specific plaque communities and how these biological variables intersect with clinical caries-risk classification.

Antimicrobial susceptibility varied substantially among patient-derived biofilms but was not associated with clinical caries-risk status or age. Among the agents tested, CHX showed the highest antibiofilm activity, while NaF consistently produced the lowest biomass reduction. Although the greater activity of CHX is consistent with its well-established use in dentistry (33), an interesting finding was the wide range of CHX susceptibility among patients: a subset of biofilms required concentrations orders of magnitude higher than the most susceptible samples to achieve the same biomass reduction. This variability demonstrates substantial patient-specific differences and suggests that a single antimicrobial concentration may not produce a consistent antibiofilm effect across different plaque communities (11). Because clinical caries is associated with a dysbiotic plaque environment, we initially hypothesized that these ecological differences might be also related to antimicrobial susceptibility (1). However, our findings suggest that patients with similar clinical risk may still harbor biofilms with different antimicrobial responses. This lack of association may reflect that clinical caries risk and antimicrobial susceptibility capture different aspects of plaque biology, with antimicrobial response influenced by patient-specific biofilm factors that are not captured by clinical risk scores.

The relationship between biomass reduction and bacterial viability depended on the tested agent, highlighting the importance of assessing biomass and CFU together. Crystal violet staining measures total attached biofilm biomass, including bacterial cells and matrix, without distinguishing between viable and nonviable cells, whereas CFU quantification measures the viable culturable bacterial population (34). The relationship between biomass reduction and loss of viability differed among tested agents. For CHX, vancomycin, and tetracycline, reductions in biomass were closely associated with reductions in viable cells, whereas this relationship was weaker for erythromycin and absent for NaF. These differences reinforce that changes in biofilm biomass do not always directly reflect changes in bacterial viability. CHX disrupts bacterial membranes, while vancomycin inhibits cell-wall synthesis, both leading to bacterial killing (35, 36). In contrast, tetracycline and erythromycin are primarily bacteriostatic and inhibit bacterial growth rather than directly killing cells (37). However, this classification is not absolute, as tetracyclines and macrolides can show bactericidal activity depending on the bacterial species and experimental conditions (38). Despite this, tetracycline showed a stronger relationship between biomass reduction and loss of viable cells than erythromycin. NaF represents a different type of agent, with its remineralizing activity by protecting hydroxyapatite, and effects on bacterial metabolism rather than direct bacterial killing (39). Accordingly, the limited biomass reduction observed with NaF should not necessarily be interpreted as low anticaries activity, since fluoride does not disrupt the extracellular matrix (directly targeting the attached biomass measured by the crystal violet assay) (40). Fluoride effects may be better captured by measures of biofilm metabolism, acid production, and enamel mineral loss (41).

Microbiome analysis showed substantial variation in plaque composition among patients, with overlapping profiles between caries-risk groups. Rather than a global compositional difference, high-risk patients showed enrichment of specific acidogenic taxa, most notably *S. mutans*. This pattern fits the ecological plaque hypothesis, which attributes caries to the selective enrichment and increased acid production of particular members of the resident community rather than to replacement of the community as a whole (1). Additionally, although *Streptococcus*, *Veillonella*, *Actinomyces*, *Gemella*, and *Neisseria* were among the dominant genera across samples, their relative abundance varied between patients. Previous studies of pediatric supragingival plaque have demonstrated substantial between-child variation, often greater than within-child temporal variation, highlighting the individualized and site-specific organization of plaque microbial communities (42, 43). Among these taxa, *S. mutans* showed the strongest species-level association with the high-caries-risk group. Although *S. mutans* represented a relatively small proportion of the overall plaque community, its higher abundance in high-risk patients is relevant because this species is well-associated with dental caries, and longitudinal studies have shown that its enrichment can precede disease development (2, 44). Importantly, other species found at higher abundance in our high-caries-risk group, such as *V. atypica*, have also been associated with future caries development in longitudinal studies (44). *Veillonella* species utilize lactate produced by acidogenic bacteria, such as *S. mutans* during carbohydrate fermentation, as an energy source, converting it into other organic acids (e.g.: acetate and propionate) to support metabolic cross-feeding and maintain an acidogenic plaque community (45). Beyond these species-level differences, plaque samples from high-caries-risk also showed fewer positive associations between bacterial species. Previous studies have shown that microbial association networks differ between caries-affected and caries-free communities, suggesting that more substantial shifts in bacterial association may be detected only with the presence of caries disease (46).

The plaque resistome showed patient-to-patient variation, with *tetM*, *ermB*, and *qacJ* the most abundant ARGs. Among the resistance determinants evaluated, *tetM* showed the highest abundance overall, consistent with previous studies identifying this gene as one of the most prevalent ARGs in the oral resistome (47–50). Interestingly, *tetM* also showed a positive trend with tetracycline BIC, suggesting some correspondence between its abundance and tetracycline susceptibility. The relevance of *tetM* is supported by its well-established association with Tn*916*-family integrative and conjugative elements (ICEs) in oral streptococci, which can also carry *ermB* (51). In our samples, the MGE-associated markers *int/xis* were detected across plaque samples and showed patient-to-patient variation (Fig. S2A). Integrase (*int*) and excisionase (*xis*) genes are involved in the excision of ICEs, an important step in the life cycle of Tn*916-*like elements (51). Although our study did not directly evaluate transfer of these elements, previous studies have demonstrated horizontal transfer of Tn916-like elements carrying tetracycline resistance within dental plaque biofilm and between oral bacteria isolates (13, 52). Collectively, these findings support the role of dental plaque as an active reservoir of mobile resistance determinants(47).

Genotype-phenotype relationships were limited, with most ARGs showing no significant relationship with their corresponding antimicrobial BIC. The most evident relationship involved *vanA* and the antibiotic vancomycin. Although *vanA* is predominantly associated with enterococci, it can be carried by mobile genetic elements such as Tn*1546*, including transferable plasmids, which may facilitate its dissemination between bacterial hosts (53). This association should be interpreted cautiously because VanA-type resistance requires a coordinated five-gene core system composed of *vanR, vanS, vanH, vanA,* and *vanX*, rather than *vanA* alone (36). In the present study, qPCR quantified *vanA* but did not assess the full *vanA* resistance gene cluster and therefore could not confirm the presence of a complete functional resistance system. Notably, *S. mutans* abundance also showed a positive correlation with *qacJ* abundance, indicating that plaque communities enriched in *S. mutans* also tended to contain higher levels of this possible resistance determinant. *qacJ* encodes an efflux transporter belonging to the small multidrug resistance (SMR) family, associated with reduced susceptibility to quaternary ammonium compounds (48). This correlation does not indicate that *S. mutans* carries *qacJ.* Previous genomic analysis identified a *qacJ*-associated integrative and mobilizable element (IME) in several oral streptococci, including *S. oralis*, *S. australis*, *S. mitis*, and *S. salivarius*; however, no evidence has been found of this element among 267 *S. mutans* genomes analyzed (51). Therefore, the association observed here may reflect the co-occurrence of *S. mutans* with other bacteria harboring *qacJ*, or a shared selective pressure, such as previous antiseptic exposure. Importantly, the *qacJ*-associated IME described previously also contained the *rep* region targeted by our qPCR assay (51). The *rep* marker was detected in our patient samples (Fig. S2B), consistent with the possible presence of this type of mobile genetic element in plaque. Because qPCR cannot determine whether rep and qacJ are physically linked within the same element in our samples, nor identify the bacterial host carrying them, further investigations are needed to define the genetic context and bacterial species harboring *qacJ* in oral plaque.

The genotype-phenotype relationships were not consistent across all resistance determinants, suggesting that resistance in plaque is not always determined only by the presence or abundance of individual ARGs. In biofilm cultures, antimicrobial tolerance may also be influenced by the extracellular matrix, reduced antimicrobial penetration, persister cells, metabolic state, microbial composition, and interactions between species(47, 54, 55). Part of the discordance may also reflect the use of a defined qPCR panel of ARGs, since other known or unknown resistance genes may contribute to the observed phenotypes. Further mechanistic studies are needed to determine whether specific resistance genes directly contribute to these phenotypes and to identify other biofilm and community factors that may also affect tolerance (55).

This study has both methodological strengths and limitations. Full-length 16S rRNA gene sequencing using Oxford Nanopore technology provided detailed characterization of the plaque microbial communities (25). Our approach combined quantitative ARG analysis with phenotypic antimicrobial susceptibility testing. ARG abundance quantified the burden of specific resistance determinants within each plaque community, while BIC measured the response of the corresponding patient-derived biofilm to antimicrobial exposure. This allowed direct comparison between resistance gene abundance and antimicrobial phenotype within the same patient-derived community. Although the sample size may have limited the statistical power to detect modest associations between clinical variables, studies of microbiome community structure can detect moderate-to-large effects in cohorts of this scale, depending on within-group variability and effect size (56, 57). ARG abundance was quantified from a standardized mass of template DNA rather than normalized to 16S rRNA gene copy number, so values reflect gene copies per unit of community DNA and not per bacterial genome. Lastly, the pre-culture step used to establish the biofilms should be considered when interpreting the findings, as the resulting communities may not completely reflect the composition of intact dental plaque (58).

The substantial variation observed between patients suggests that individual differences in biofilm susceptibility and resistance profiles may be relevant for future plaque-control strategies. From a translational perspective, the patient-to-patient variation in antimicrobial susceptibility supports future investigations of personalized plaque-control strategies, including whether locally applied antimicrobial agents and concentrations could be selected based on patient-specific biofilm susceptibility. Importantly, antimicrobial susceptibility was not associated with clinical caries-risk classification, suggesting that caries risk alone may not predict how a plaque biofilm will respond to antimicrobial treatment. Future studies should evaluate whether patient-specific biofilm susceptibility could complement clinical risk assessment when selecting local antimicrobial strategies. Additionally, mechanistic studies are also needed to determine how ARGs contribute to antimicrobial tolerance within complex plaque communities and to identify the bacterial hosts and MGEs carrying these determinants (51, 54, 55). Determining if highly abundant ARGs are carried by transferable elements and can undergo horizontal gene transfer within dental plaque would help define the role of the oral biofilm as a reservoir for resistance dissemination (13). Lastly, integrating antimicrobial susceptibility, microbiome, resistome, and MGE analyses could uncover a more complete framework for targeted antimicrobial strategies in the oral cavity and help control the dissemination of antimicrobial resistance.

## Acknowledgements

This work was supported by the National Institute of Dental and Craniofacial Research (NIDCR) of the National Institutes of Health under award numbers R01DE033403 (to R.C.S. and L.K.M.) and R90DE022530 (to L.M.D.).

---

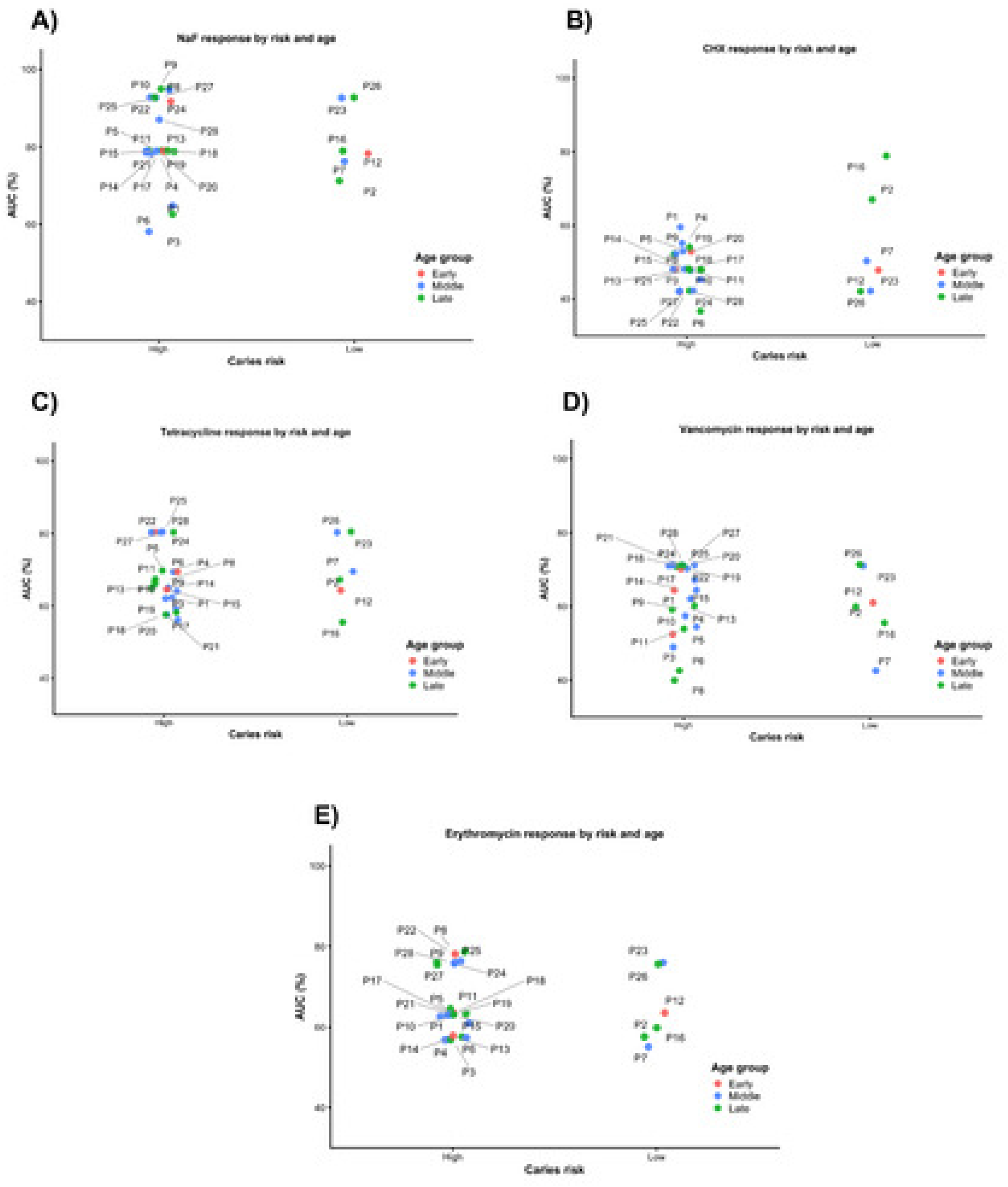

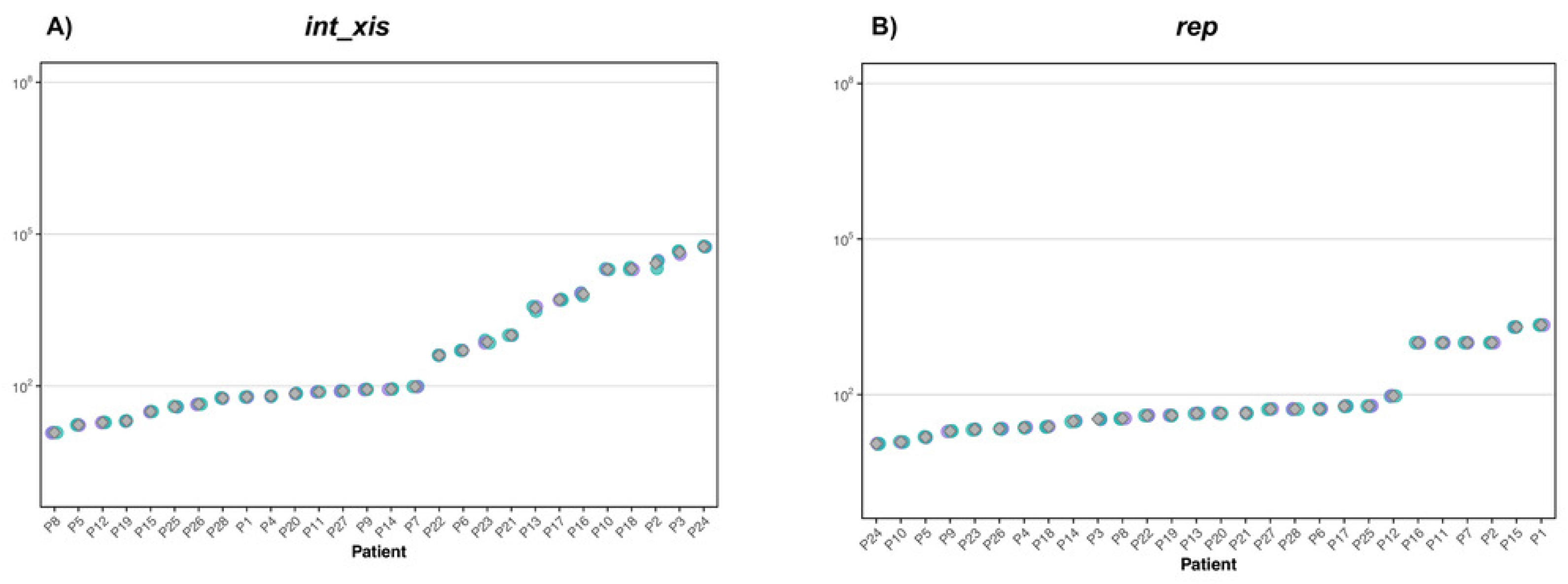

